# Control of water intake by glucagon-like peptide-1 action in the anteroventral third ventricle region

**DOI:** 10.64898/2026.12.14.772915

**Authors:** Sydney A. David, Melanie R. Barry, MacKenzie N. Pearson, Johanna L. Sirkin, Destiny J. Brakey, Bo W. Sortman, Matthew J. Paul, Derek Daniels

## Abstract

Glucagon-like peptide-1 (GLP-1) has well-established roles in the control of eating and drinking. A better understanding of this system, and the elucidation of any thirst-specific portions of the circuits, could help refine treatments to reduce the risk of dehydration in patients using drugs that target the GLP-1 system. Identification of the relevant substrates is difficult because of the overlap between eating- and drinking-relevant circuits and the large number of brain areas that express GLP-1R. Here, we demonstrate that the vasopressin-deficient Brattleboro rat has exaggerated thirst suppression, but normal eating suppression, after GLP-1R agonist treatment providing a unique model to isolate thirst-relevant elements of the GLP-1 system. Leveraging this system, we examined Fos- and GLP-1R-immunorectivity after dehydration. These experiments highlighted the anteroventral third ventricle (AV3V) as a potential key structure. Building upon this finding, chemogenetic activation of AV3V-projecting hindbrain neurons reduced water intake, without altering food intake. Immunohistochemical analysis found overlap in these cells and GLP-1 production. We also used TRAP to identify and subsequently chemogenetically activate a subset of AV3V-projecting hindbrain neurons to show that these cells are preferentially important for drinking, rather than eating. Finally, direct injection of a GLP-1R agonist into the AV3V reduced water intake, without an observable effect on food intake. These findings enhance our understanding of GLP-1-mediated fluid intake control and identify a pathway from hindbrain GLP-1 neurons to the AV3V as a key circuit in the control of drinking by GLP-1.

**Highlights:**

- Brattleboro rats are hypersensitive to the thirst-suppressing effects of GLP-1
- Analysis of Fos and GLP-1R immunoreactivity suggested the AV3V as a key site
- Activating AV3V projecting hindbrain neurons selectively decreased drinking
- Direct injection of exendin-4 into the AV3V selectively decreased drinking
- This convergent evidence points to the AV3V as a critical site of GLP-1 action

## Introduction

Although much is known about the generation of thirst and its importance in sustaining life, ^1,2^ the control of thirst satiation is far less understood. Glucagon-like peptide-1 (GLP-1) is a suspected factor in the termination of thirst and has a well-established role in the suppression of both food and fluid intakes.^3–13^ Therapies involving GLP-1 receptor (GLP-1R) agonists are effective in reducing both food intake and body weight, supported by substantial evidence linking endogenous GLP-1 to appetite regulation.^3,14,15^ These therapies, however, carry a significant risk of dehydration, that could result from a lack of thirst that occurs after adverse reactions to the drugs, such as nausea or diarrhea, that challenge fluid homeostasis. Disentangling elements of the GLP-1 system that are specific to thirst could help solve this problem. Hope for this possibility arises from recent research suggesting that the diverse effects of GLP-1R agonists occur through distinct neural pathways with separable elements. For example, recent studies found separable elements in the area postrema (AP) and the nucleus of the solitary tract (NTS) that separately control nausea or hypophagia.^16^ This highlights the separability of portions of the GLP-1 system based on function. With respect to the control of thirst, there is evidence to suggest the existence of distinct neural circuits that are separable from those that control eating.^3,6,9,10,17–19^ Despite the importance of GLP-1 in regulating hydration, the specific mechanisms involved remain ambiguous. Additionally, disentangling the putative GLP-1 populations that regulate thirst, but not caloric intake is difficult given the large behavioral overlap between eating and drinking and the number of neuronal populations that are sensitive to GLP-1. Recent work points to the possibility that Brattleboro rats could be helpful in this respect.^17,20^

Brattleboro rats have been used as an important model for studying hereditary diabetes insipidus.^21^ This disorder is marked by excessive urination, which then drives excessive drinking.^21–23^ The underlying cause for this in Brattleboro rats is a single base-pair deletion in the vasopressin gene that prevents proper synthesis and folding of the peptide, thereby preventing its release into circulation.^24^ Without vasopressin, the kidneys in these rats are unable to conserve water, leading to the production of very large amounts of dilute urine and elevated body sodium levels.^25^ This imbalance produces persistent polydipsia and creates a near constant state of mild dehydration in Brattleboro rats.^22^ Under normal circumstances, drinking and ingesting such large volumes of water would trigger thirst satiation mechanisms, yet the chronic intake observed in Brattleboro rats suggests either that they override these signals or that their satiety systems function differently from rats with functioning vasopressin. Our lab has shown that central injections of the GLP-1R agonist exendin 4 (Ex4) has an augmented effect on water but not food suppression in Brattleboro rats.^17^ We also have found that polydipsia alone is insufficient to generate a hyper-responsive fluid intake suppression by Ex4, and that Brattleboro rats have at least some persistent hyper-responsivity to Ex4, even after alleviation of their polydipsia.^20^ This selective enhancement of the drinking response makes the Brattleboro rat an ideal model for identifying the brain circuits through which GLP-1 regulates fluid intake independently of its effects on eating. To this end, we designed experiments using both indirect and direct approaches to identify where GLP-1 signaling acts in the brain to regulate thirst and water intake, independently of feeding.

## Results

### Experiment 1: Brattleboro rats are selectively hypersensitive to the effect of GLP-1R agonist treatment on drinking

Brattleboro rats have an exaggerated suppression of thirst in response to GLP-1R agonist treatment.^20^ To further characterize this response and test for hypersensitivity (responding to lower doses of the drug), we performed a dose-response analysis of the effects of the GLP-1R agonist Ex4. To account for baseline differences in intake between animals and conditions, water and food intake were normalized to the mean vehicle intake within each genotype and sex condition. Analysis of normalized water intake showed a significant main effect of dose (*F*(5, 175) = 51.29, *p* < 0.001) and genotype (*F*(1, 35) = 160.57, *p* < 0.001), as well as a significant dose × genotype interaction (*F*(5, 175) = 15.26, *p* < 0.001; Figure 1A). The results of this analysis were similar to that on raw intake data (not shown) in that Brattleboro rats exhibited greater suppression of water intake across doses and also responded to lower doses of Ex4 than did wildtype controls (Figure 1A, *p* < 0.01). These findings replicate previous demonstrations of hyperresponsivity to GLP-1R agonist treatment^20^ and extend those findings by demonstrating that Brattleboro rats respond to doses that are too low to suppress thirst in wildtype rats.

**Figure 1.**
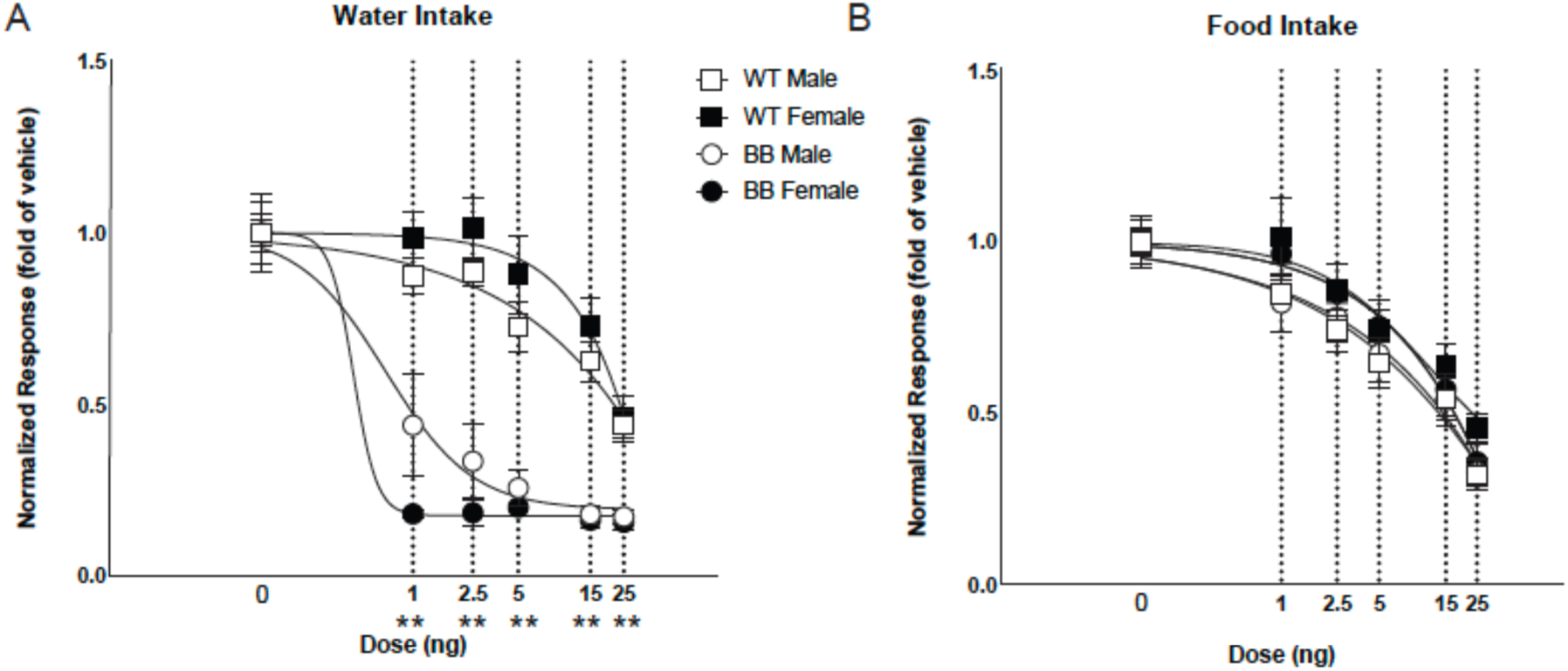
Brattleboro rats exhibit enhanced sensitivity to the antidipsogenic effects of exendin-4. Effects of exendin-4 (Ex4) on water and food intake in Brattleboro and wildtype rats. Rats received vehicle or Ex4 (1, 2.5, 5, 15, or 25 ng) in a repeated-measures design. **(A)** Water intake normalized to each group’s mean vehicle intake. Brattleboro rats exhibited greater suppression of water intake across doses and responded at lower Ex4 doses than wildtype controls. **(B)** Food intake normalized to each group’s mean vehicle intake. Ex4 reduced food intake in both genotypes, with no genotype or dose × genotype interaction. Data are expressed as percent of vehicle intake. Asterisks throughout the figure indicate significant differences within a graph (p ≤ 0.01). Abbreviations used: wildtype, WT; Brattleboro, BB.

Food intake also was affected by GLP-1, but without any notable differences between the two genotypes. Analysis of food intake data normalized as described for water intake found a significant main effect of Ex4 dose (*F*(5, 175) = 50.09, *p* < 0.001; Figure 1B), but no effect of genotype (*F*(1, 35) = 0.20, *p* = 0.66) and no dose × genotype interaction (*F*(5, 175) = 0.19, *p* = 0.97). This pattern was the same in the analysis of non-normalized data (not shown). These findings are consistent with previous studies showing that the enhanced GLP-1R response in Brattleboro rats is selective for the control of fluid intake without any differences in food intake. Moreover, the present experiment extends previous findings by demonstrating similar food intake responses across a wide range of doses. Hence, it is unlikely that genotype differences would emerge at specific doses. These findings are consistent with the well-established effects of GLP-1R agonists on food intake and support previous findings that Brattleboro and wildtype rats exhibit similar sensitivity to the feeding-suppressive effects of GLP-1R agonism.^17,20^

Sex differences were also evaluated. For water intake, there was a significant main effect of sex (*F*(1, 35) = 11.69, *p* = 0.002), indicating overall differences in intake between males and females. In addition, a significant genotype × sex interaction was detected (*F*(1, 35) = 10.31, *p* = 0.003), indicating that the magnitude and/or direction of sex differences in water intake varied between genotypes. No significant dose × sex (*F*(5, 175) = 0.83, *p* = 0.72) or dose × genotype × sex interactions (*F*(5, 175) = 0.13, *p* = 0.99) were observed. No significant sex-related interactions were detected for normalized water intake. For food intake, sex did not significantly influence responses to Ex4 (all *p* > 0.05). For normalized food intake, there was a significant main effect of sex (*F*(1, 35) = 9.11, *p* = 0.005), indicating overall differences between males and females; however, no significant interactions involving sex were detected (all *p* > 0.05).

Collectively, these findings demonstrate that Brattleboro rats exhibit an enhanced behavioral response to GLP-1-induced suppression of drinking. Brattleboro rats responded to lower doses of Ex4 and showed larger reductions in water intake than wildtype controls, consistent with both increased sensitivity and increased responsiveness. In contrast, the effects of Ex4 on food intake were similar between genotypes, suggesting that the enhanced response is specific to fluid regulation rather than a generalized increase in GLP-1 sensitivity.

### Experiment 2: Hydration- and genotype-dependent changes in Fos immunoreactivity in central thirst circuits

To test if rehydration differentially affects neuronal activation in Brattleboro and wildtype rats we water deprived rats before allowing approximately half of the rats to drink. The period of dehydration for the different strains of rats (24 h for wildtype rats and 6 h for Brattleboro rats) was based on previous studies and was selected to produce equivalent levels of water intake by the two genotypes of rats (add a reference to Destiny’s paper). Fos-immunoreactivity was quantified in nine brain regions that were selected either *a priori* because of their established roles in fluid balance and thirst control or that were included based on the appearance of subjectively notable Fos-immunoreactivity in an initial scan of a subset of animals. The areas selected for further analysis were the subfornical organ (SFO), supraoptic nucleus (SON), anteroventral third ventricle region (AV3V), nucleus of the solitary tract (NTS), septohypothalamic nucleus (SHY), stria terminalis medial division (STMA), ventromedial preoptic nucleus (VMPO), suprachiasmatic nucleus (SCN), and paraventricular thalamic nucleus (PVH).

Analyses of Fos in the brain areas noted above did not detect sex differences. The data were, therefore, collapsed across sex. In the SHY, STMA, VMPO, SCN, and PVA we did not detect differences based on condition, genotype, or their interaction (data not shown). We detected significant differences in four regions: NTS, PVH, SON, SFO. Representative images are shown in Figure 2B. A heat map of the areas quantified is shown in Figure 2A, but only two of these regions, the NTS and AV3V, had a genotype x condition interaction that was consistent with the behavioral differences observed after GLP-1R agonist treatment. In the NTS (Figure 2C), we detected significant effects of condition (*F*(1, 40) = 14.74, *p* = 0.02), genotype (*F*(1, 40) = 5.96, *p* = 0.02), and the genotype × condition interaction (*F*(1, 40) = 4.02, *p* = 0.05). Both genotypes exhibited reduced NTS activation following water deprivation relative to water access; however, the difference in Fos activation across water access condition was greater in WT compared to Brattleboro rats (Figure 2C). In the AV3V, there was a significant genotype × condition interaction (*F*(1, 40) = 4.10, *p* = 0.05), with no main effects of condition (*F*(1, 40) = 0.25, *p* = 0.62) or genotype (*F*(1, 40) = 2.50, *p* = 0.12). Post hoc analyses revealed wildtype rats showed lower AV3V activation following water deprivation, whereas Brattleboro rats showed lower activation following water access prior to perfusion.

**Figure 2.**
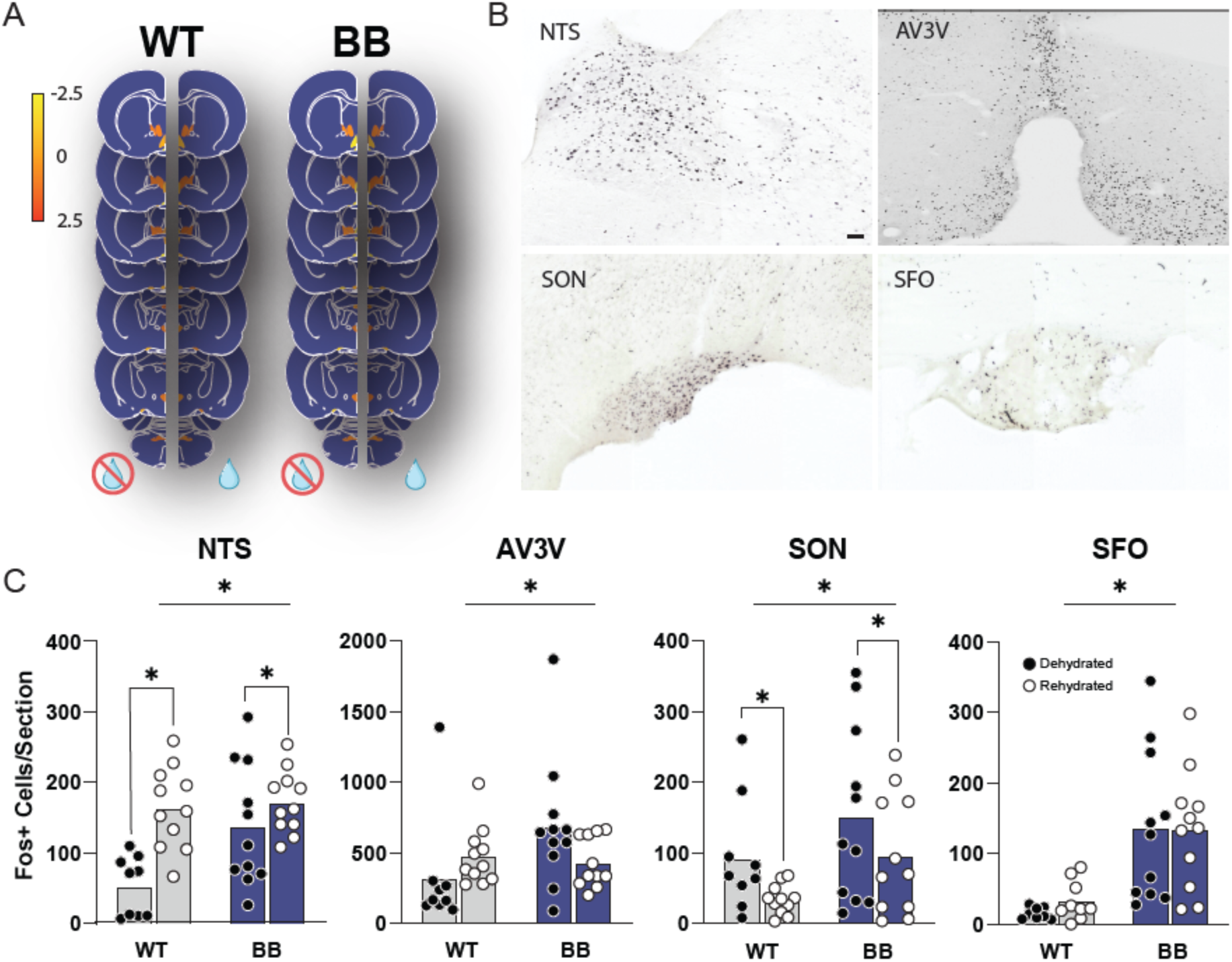
Hydration state and genotype differentially influence neuronal activation in Brattleboro rats. Fos immunoreactivity in Brattleboro and wildtype rats following dehydration or water access prior to perfusion. (A) Schematic heat map illustrating brain regions analyzed for Fos immunoreactivity. The color scale represents a z-score of the number of Fos-immunoreactive cells in each brain area, normalized by the area of the ROI measured. (B) Representative images of the nucleus of the solitary tract (NTS), anteroventral third ventricle region (AV3V) supraoptic nucleus (SON), and subfornical organ (SFO). (C) NTS Fos immunoreactivity differed by condition and genotype, with a genotype × condition interaction. In the SON, significant main effects of hydration condition and genotype were observed, with both wildtype and Brattleboro rats exhibiting greater Fos immunoreactivity following water deprivation compared with rehydration. Brattleboro rats also exhibited greater overall Fos immunoreactivity than wildtype rats. AV3V had a genotype × condition interaction detected. SFO showed greater Fos immunoreactivity was detected in Brattleboro than wildtype rats independent of hydration condition. Asterisks indicate significant effects of hydration condition, genotype, or genotype × condition interaction, as appropriate, and significant post hoc comparisons between groups (p ≤ 0.05). Abbreviations used: wildtype, WT; Brattleboro, BB.

In the SON, significant main effects of hydration condition (*F*(1, 40) = 4.59, *p* = 0.04) and genotype (*F*(1, 40) = 5.16, *p* = 0.03) were observed, with no significant genotype × condition interaction (*F*(1, 40) = 4.59, *p* = 0.92). Post hoc analyses revealed that both wildtype and Brattleboro rats exhibited greater Fos immunoreactivity following water deprivation compared with rehydration. Additionally, Brattleboro rats exhibited greater overall Fos immunoreactivity than WT rats. In the SFO, there was a significant main effect of genotype (*F*(1, 37) = 21.16, *p* < 0.001). Neither condition (*F*(1, 37) = 0.11, *p* = 0.74) nor the genotype × condition interaction (*F*(1, 37) = 0.18, *p* = 0.68) was significant (Figure 2C). These data implicate the NTS, the source of GLP-1 in the brain, and the AV3V, which expresses GLP-1R, in the observed differences between Brattleboro and wildtype rats after injections of Ex4.

### Experiment 3: Hydration- and genotype-dependent changes in GLP-1R immunoreactivity in central thirst circuits

Using a similar strategy as described for the analysis of Fos-immunoreactivity, we quantified GLP-1R-immunoreactivity in eleven brain regions: the NTS, area postrema (AP), AV3V, arcuate nucleus (ARC), SFO, SON, SHY, STMA, VMPO, SCN, and PVH.

We did not detect sex differences in any of the analyses and, therefore, collapsed across sex. In the SHY, SFO, SON, ARC, STMA, VMPO, SCN, and PVH we did not detect differences based on condition, genotype, or their interaction (Data not shown). Three regions exhibited significant effects. Heat map of areas quantified are shown (Figure 3C). Representative images are shown in Figure 3B. In the NTS, significant main effects of genotype (*F*(1, 26) = 49.45, *p* < 0.001) and condition (*F*(1, 26) = 45.08, *p* < 0.001) were observed, with no significant genotype × condition interaction (*F*(1, 26) = 0.57, *p* = 0.46). Across conditions, Brattleboro rats exhibited greater GLP-1R immunoreactivity than wildtype rats, and rehydrated animals exhibited greater GLP-1R immunoreactivity than dehydrated animals (Figure 3C). The PVH showed no effect of genotype (*F*(1, 26) = 0.31, *p* = 0.58) or interaction (*F*(1, 26) = 0.30, *p* = 0.59), although a significant main effect of condition was detected (*F*(1, 26) = 15.32, *p* < 0.001; Figure 3C).

**Figure 3.**
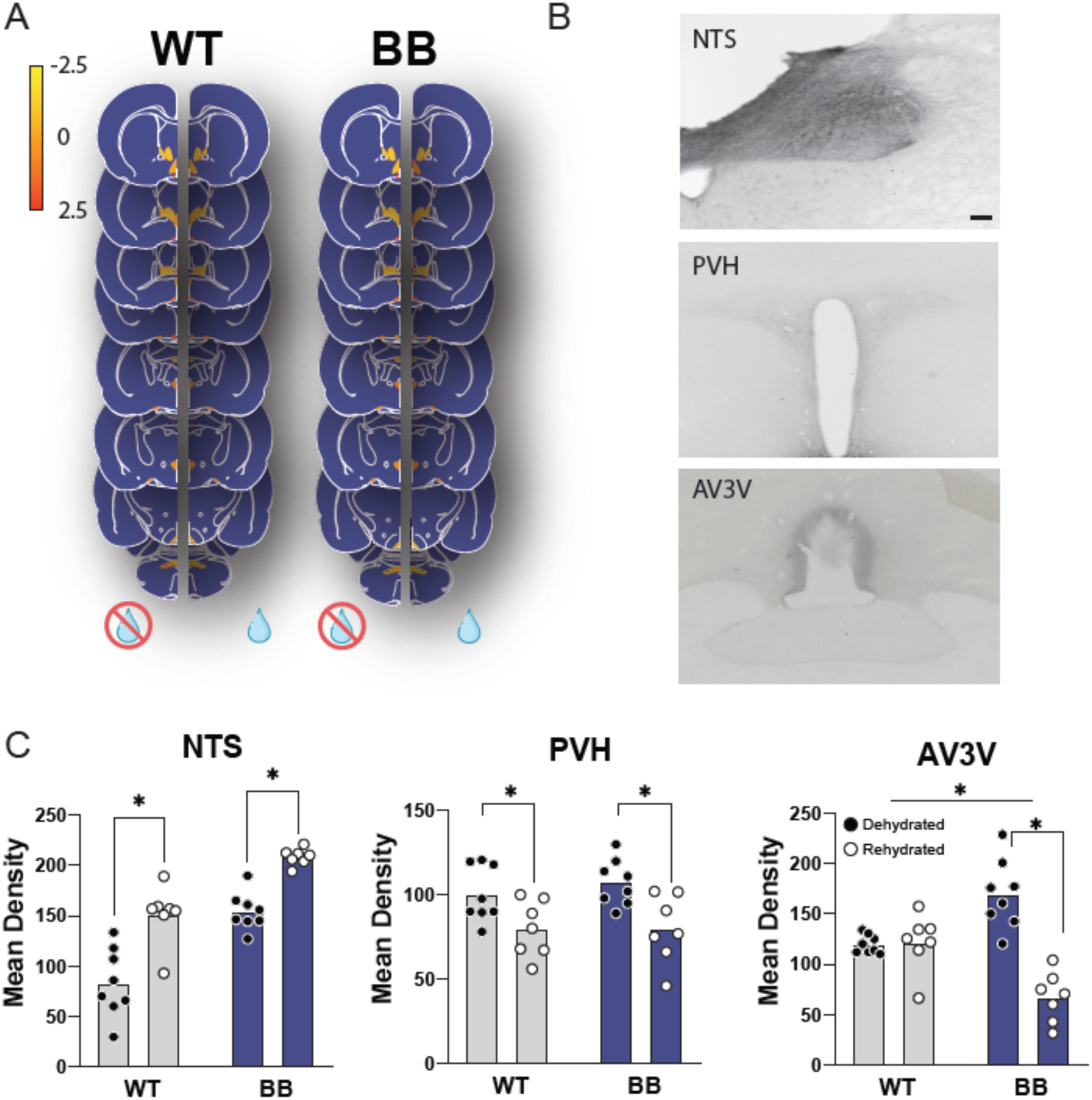
GLP-1 receptor immunoreactivity is altered by genotype and hydration state in Brattleboro rats. GLP-1 receptor (GLP-1R) immunoreactivity in Brattleboro and wildtype rats following dehydration or rehydration. **(A)** Schematic heat map illustrating brain regions analyzed for GLP-1R immunoreactivity. The color scale represents a z-score of the optical density in each brain area. **(B)** Representative images of the nucleus of the solitary tract (NTS), paraventricular thalamic nucleus (PVH), and anteroventral third ventricle region (AV3V). **(C)** NTS showed greater GLP-1R immunoreactivity was detected in Brattleboro than wildtype rats and in rehydrated compared with dehydrated animals. PVH showed GLP-1R immunoreactivity differed by hydration condition but not genotype. AV3V showed GLP-1R immunoreactivity differed by hydration condition and a genotype × condition interaction was detected. Scale bar 100µm. Asterisks indicate significant effects of hydration condition, genotype, or genotype × condition interaction, as appropriate, and significant post hoc comparisons between groups (p ≤ 0.05). Abbreviations used: wildtype, WT; Brattleboro, BB.

In the AV3V, a significant main effect of condition was observed (*F*(1, 26) = 28.22, *p* < 0.001), as well as a significant genotype × condition interaction (*F*(1, 26) = 31.01, *p* < 0.001). There was no main effect of genotype (*F*(1, 26) = 0.07, *p* = 0.79). Post hoc analyses revealed that Brattleboro rats exhibited increased GLP-1R immunoreactivity following rehydration compared with dehydration. In addition, Brattleboro rats displayed greater AV3V GLP-1R immunoreactivity than wildtype rats within both dehydration and rehydration conditions (all *p* < 0.01; Figure 3C).

Together, these findings indicate that GLP-1R expression is selectively altered within key components of the central thirst network. The strongest effects were observed in the NTS and AV3V, where genotype, hydration state, or both significantly influenced GLP-1R immunoreactivity. Of particular interest was the small number of brain regions in which we detected an interaction between hydration status and genotype. These data, along with the NTS being the primary source of endogenous GLP-1 in the brain, and with the presence of drinking-relevant GLP-1R-producing cells in the AV3V (specifically in the median preoptic nucleus portion of the AV3V)[cite the Augustine paper that’s currently 19 in the references], led us to hypothesize that a hindbrain-to-AV3V circuit is responsible for the control of thirst by GLP-1.

### Experiment 4: Chemogenetic activation of hindbrain-to-AV3V pathway differentially controls drinking and feeding

Building upon the findings from experiments using Brattleboro rats, we tested if activation of a hindbrain projection to the AV3V affected ingestive behaviors using a chemogenetic approach to excite AV3V-projecting hindbrain neurons in Sprague Dawley rats. Rats were given injections of retrograde virus expressing an excitatory DREADD under the hSyn promoter (0.3 μl; #50474-AAVrg; Addgene, Watertown, MA) into the AV3V and were implanted with a cannula aimed at the 4V. Three weeks later, rats were food deprived overnight and then received 4V injections of either clozapine-N-oxide (CNO, 1 μl; 18 mM) or vehicle (32% DMSO in 0.9% saline). Twenty minutes after injection, food was returned, and rats were allowed to eat freely during the dark phase. Food intake was measured 3 h later. Food intake was not affected by chemogenetic activation of this pathway (Figure 4F, *t*(29) = -1.75, *p* = 0.10).

**Figure 4.**
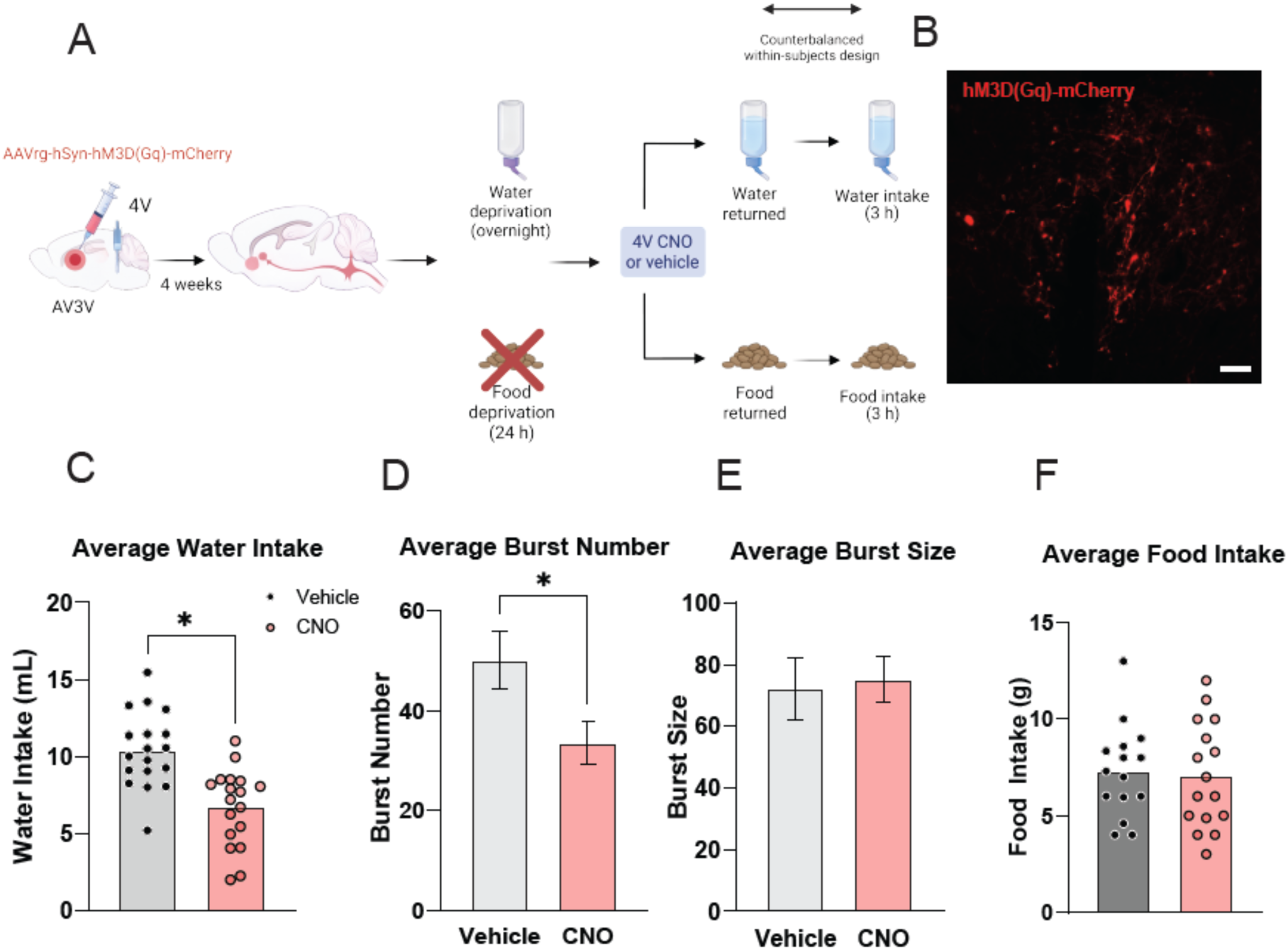
Chemogenetic activation of hindbrain neurons projecting to the AV3V selectively suppresses drinking. Effects of chemogenetic activation of hindbrain neurons projecting to the anteroventral third ventricle region (AV3V) on ingestive behavior. **(A)** Experimental design for retrograde viral targeting and chemogenetic activation of AV3V-projecting hindbrain neurons. Sprague-Dawley rats received AV3V injections of retrograde virus expressing the excitatory DREADD hM3D(Gq)-mCherry and were implanted with a fourth-ventricle (4V) cannula. **(B)** Representative verification of viral expression in the AV3V. **(C)** Food intake following vehicle or CNO administration; food intake was not significantly altered. **(D)** Water intake following 4V administration of vehicle or clozapine-N-oxide (CNO). CNO significantly reduced water intake. **(E)** CNO significantly reduced drinking burst number. **(F)** Drinking burst size was unchanged following CNO administration. Scale bar 100µm. Asterisks throughout the figure indicate significant differences within a graph (p ≤ 0.05).

To test if this same pathway had an effect on water intake, the same rats were retested in a separate experiment in which rats were water deprived overnight and then received 4V injections of either CNO, (1 μl; 18 mM) or vehicle (32% DMSO in 0.9% saline). Twenty minutes after injection, water was returned, and rats were allowed to drink freely during the dark phase. Water intake was measured 3 h later. Chemogenetic activation of hindbrain neurons projecting to the AV3V significantly decreased water intake (Figure 4C; *t*(34) = -4.13, *p* < 0.01), indicating that the observed effect was specific to fluid consumption. Analysis of drinking microstructure found that CNO administration had no effect on burst size (Figure 4E, *t*(34) = 0.47, *p* = 0.64), but significantly reduced the number of bursts (Figure 4D, *t*(34) = 2.80, *p* < 0.01). This is similar to the pattern observed after treatment with a GLP-1 receptor agonist,^18^ and indicates that the stimulation of this pathway affected intake satiation, rather than the hedonic value of the consumed water.^18,26,27^ Together, these findings demonstrate that chemogenetic activation of hindbrain neurons projecting to the AV3V selectively reduces water intake without affecting feeding behavior, and that this effect is mediated through a change in burst number.

### Experiment 5: Selective manipulation of drinking-activated NTS-to-AV3V neurons affects subsequent drinking, but not eating

The NTS contains the primary population of central GLP-1 producing neurons and plays a critical role in integrating post-ingestive signals.^3^ Hence, the NTS was the likely source of the hindbrain projection that selectively suppressed drinking without affecting food intake in our previous experiment, which implicates NTS-derived GLP-1 related signaling in thirst control. It remains unknown, however, which neuronal populations within the NTS are recruited after drinking and how these neurons are organized anatomically and project to the AV3V. To determine whether the NTS-to-AV3V pathway contains a functionally selective population of neurons associated with post-drinking signaling, we used a retrograde TRAP approach in Sprague-Dawley wildtype rats to identify and subsequently manipulate NTS neurons that both project to the AV3V and are engaged during the post-drinking period.

Post-drinking TRAP caused expression of a Cre-dependent excitatory DREADD in a restricted population of AV3V-projecting NTS neurons, allowing us to examine whether reactivation of this behaviorally relevant population selectively affected fluid intake. Chemogenetic reactivation of these post-drinking, AV3V-projecting NTS neurons decreased water intake (Figure 5A; *t*(21) = 9.56, *p* < 0.001) but had no impact on food intake (Figure 5E; *t*(21) = 0.16, *p* = 0.88). These findings demonstrate that activation of this population selectively suppresses drinking without producing a comparable suppression of feeding.

**Figure 5.**
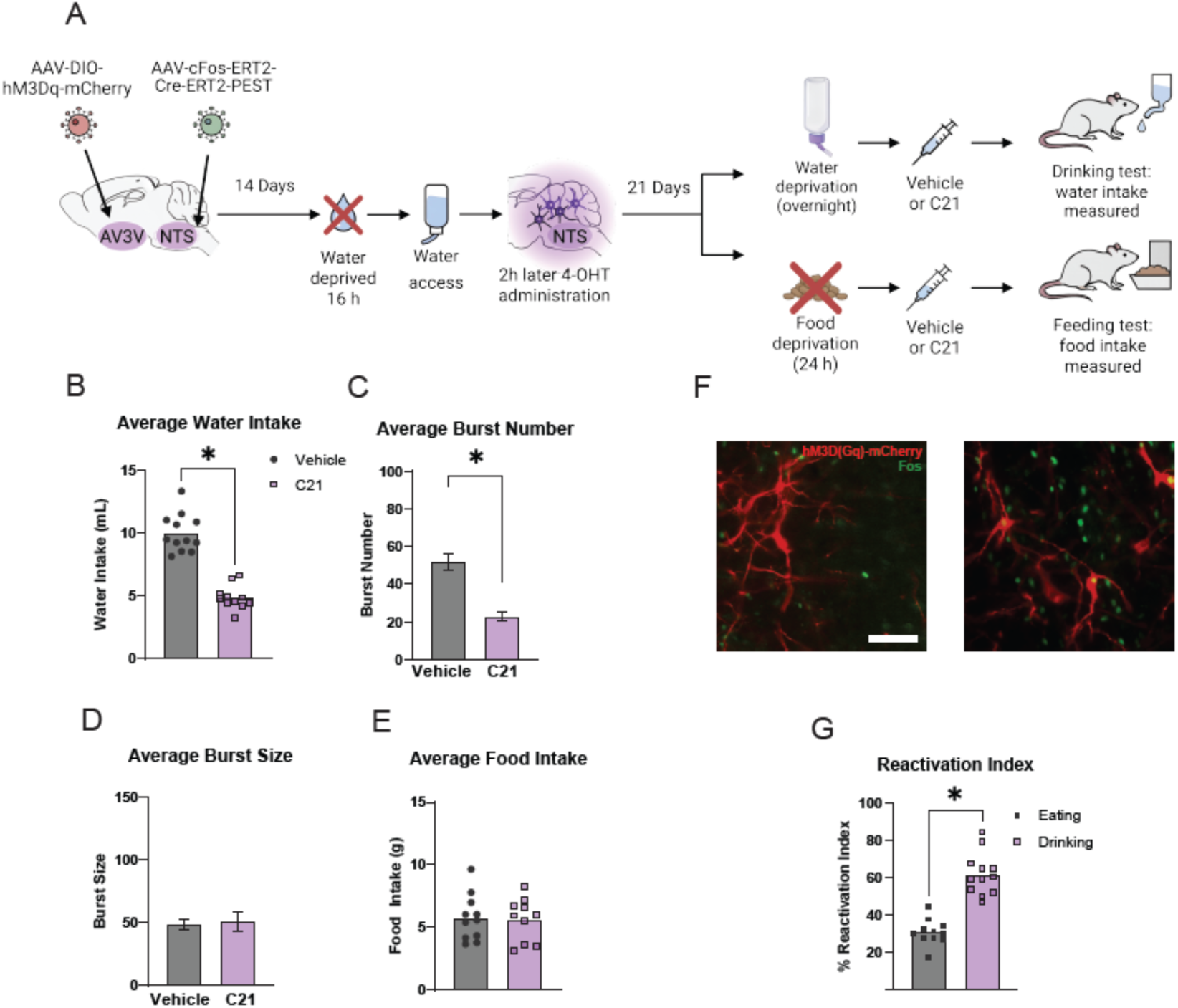
Reactivation of drinking-associated NTS-to-AV3V neurons selectively suppresses water intake. Effects of chemogenetic reactivation of post-drinking, anteroventral third ventricle region (AV3V)-projecting neurons in the nucleus of the solitary tract (NTS) identified using an activity-dependent retrograde TRAP approach. **(A)** Experimental design for activity-dependent labeling and chemogenetic manipulation of NTS neurons projecting to the anteroventral third ventricle region (AV3V) and recruited during the post-drinking period in Sprague-Dawley rats. **(B)** Water intake following vehicle or compound 21 (C21) administration. C21 significantly decreased water intake. **(C)** C21 significantly decreased drinking burst number. **(D)** Drinking burst size was unchanged. **(E)** Food intake was not significantly altered by C21 administration. Asterisks throughout the figure indicate significant differences within a graph (p ≤ 0.05). **(F-G)** Double-labeling analysis of Fos-positive and drinking associated AV3V-projecting neurons in the NTS. Representative labeling shows **(F)** Fos-positive neurons and mCherry-positive neurons, in eating group (left) and drinking group (right). **(G)** Reactivation index of eating and drinking groups. Calculated as a percent. Scale bar 100µm. Asterisks throughout the figure indicate significant differences within a graph (p ≤ 0.05).

Analysis of drinking microstructure further showed that the reduction in water intake was associated with a decrease in burst number rather than burst size. Compound 21 (C21) administration decreased the number of drinking bursts (Figure 5C; *t*(21) = 5.59, *p* < 0.001), while burst size remained unchanged (Figure 5D; *t*(21) = −0.26, *p* = 0.80). Together, these findings support the presence of a functionally selective NTS-to-AV3V neuronal population recruited following water consumption that contributes to the suppression of fluid intake independently of food intake.

Using tissue generated from experiments described above, we tested for overlap between cells that were TRAPed by the initial drinking test and that were subsequently activated by either drinking or eating (Figure 5F). This analysis found that there was a reactivation of 62% of AV3V-projecting cells in the NTS in the drinking group. In contrast, the eating group had a reactivation of 32%. This difference was found to be statistically significant (Figure 5G; *t*(21) = 7.89, *p* < 0.001), supporting the hypothesis that an NTS-to-AV3V pathway is responsible selectively for drinking.

### Experiment 6: Double-labeling analysis shows the cellular identity and projections of NTS-projecting AV3V neurons

Using tissue generated from experiments described above (shown in Figure 4), we tested for overlap between AV3V projections and GLP-1 in the NTS (Figure 6). This analysis found that 20.1% of AV3V-projecting cells in the NTS and immediately surrounding region contained GLP-1. This represented 32.5% of the GLP-1 cells that were detected, demonstrating that a subset of GLP-1 cells in the NTS project to the AV3V. This supports the hypothesis that an NTS-to-AV3V pathway is responsible for the impact of GLP-1 on drinking.

**Figure 6.**
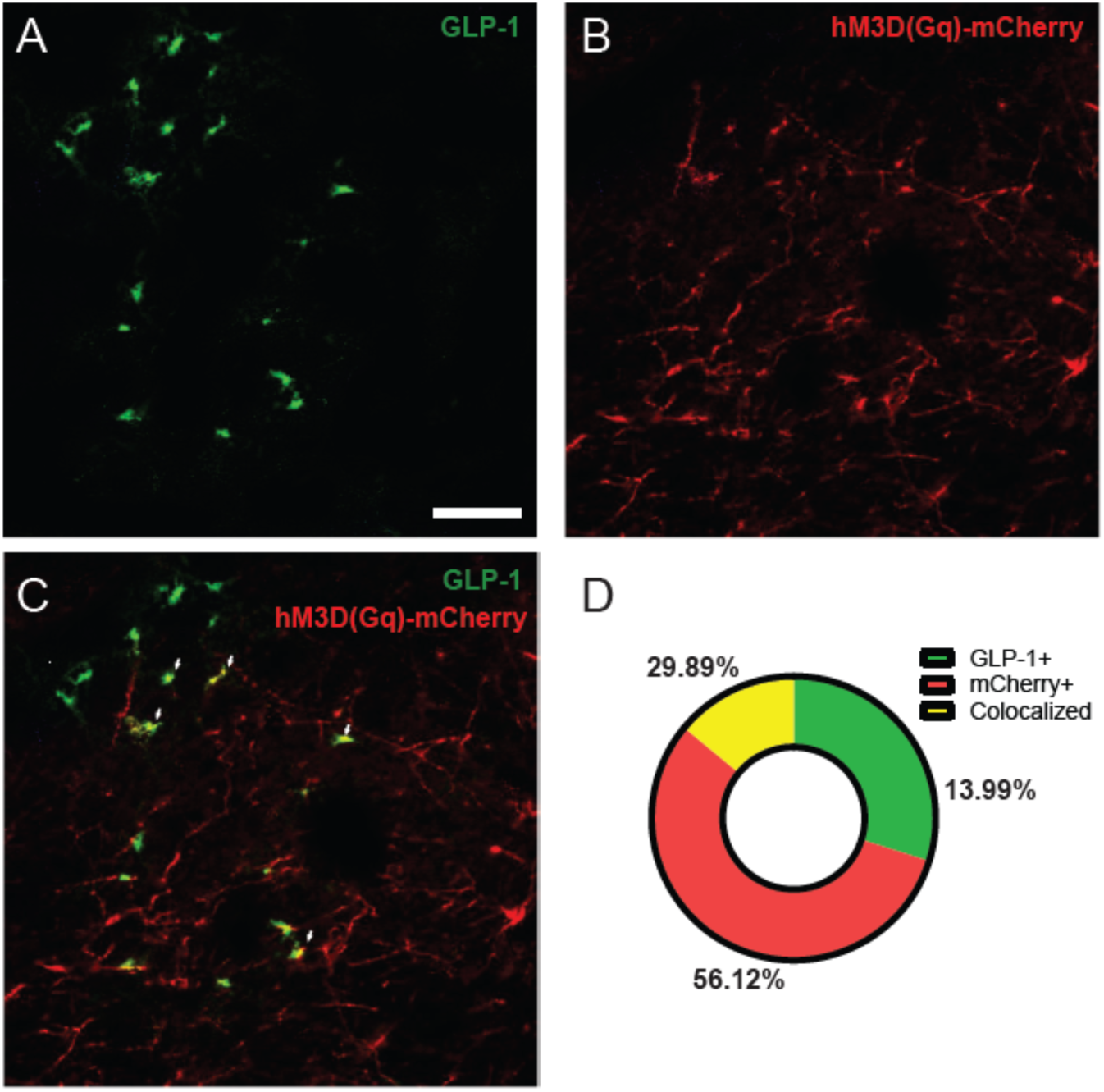
A subset of GLP-1-positive NTS neurons projects to the AV3V. Double-labeling analysis of GLP-1-positive and anteroventral third ventricle region (AV3V)-projecting neurons in the nucleus of the solitary tract (NTS). Representative labeling shows **(A)** GLP-1-positive neurons, **(B)** mCherry-positive neurons, and **(C)** double-labeled neurons. **(D)** The proportion of each cell population was calculated within each animal and then averaged across animals (n = 10). Of all labeled cells, 29.89% were GLP-1-positive only, 56.12% were mCherry-positive only, and 13.99% were double-labeled. Double-labeled neurons were identified in all animals, demonstrating that a subset of GLP-1-positive NTS neurons contributes to the NTS-to-AV3V projection. Scale bar 100µm.

### Experiment 7: AV3V Ex4 administration modulates drinking behavior in wildtype rats

Although the viral approach implicated projections to GLP-1R neurons, it did not directly indicate that GLP-1 was responsible for these actions. Therefore, we tested the importance of GLP-1 on eating and/or drinking using direct injections of Ex4 into the AV3V of Long Evans wildtype rats. Representative histological verification of AV3V cannula placements, including accurate hits and misses, is shown in Figure 7A. Misses were excluded from subsequent analyses. We first established that injection of 2.5ng of Ex4 did not affect eating or drinking after injection into the 3V (Figure 7B,C; *t*(16) = -1.13, *p* = 0.28), *t*(16) = -1.14, *p* = 0.27). In a different set of rats, direct injection of 2.5ng Ex4 into the AV3V decreased water intake (Figure 7B; *t*(24) = -2.24, *p* = 0.04), without affecting food intake (Figure 7C; *t*(24) = -1.38, *p* = 0.18). Together, these findings indicate that Ex4 injection within the AV3V plays a selective role in the control of water intake, supporting the overall finding that the AV3V is a key site for the actions of GLP-1 in the control of thirst.

**Figure 7.**
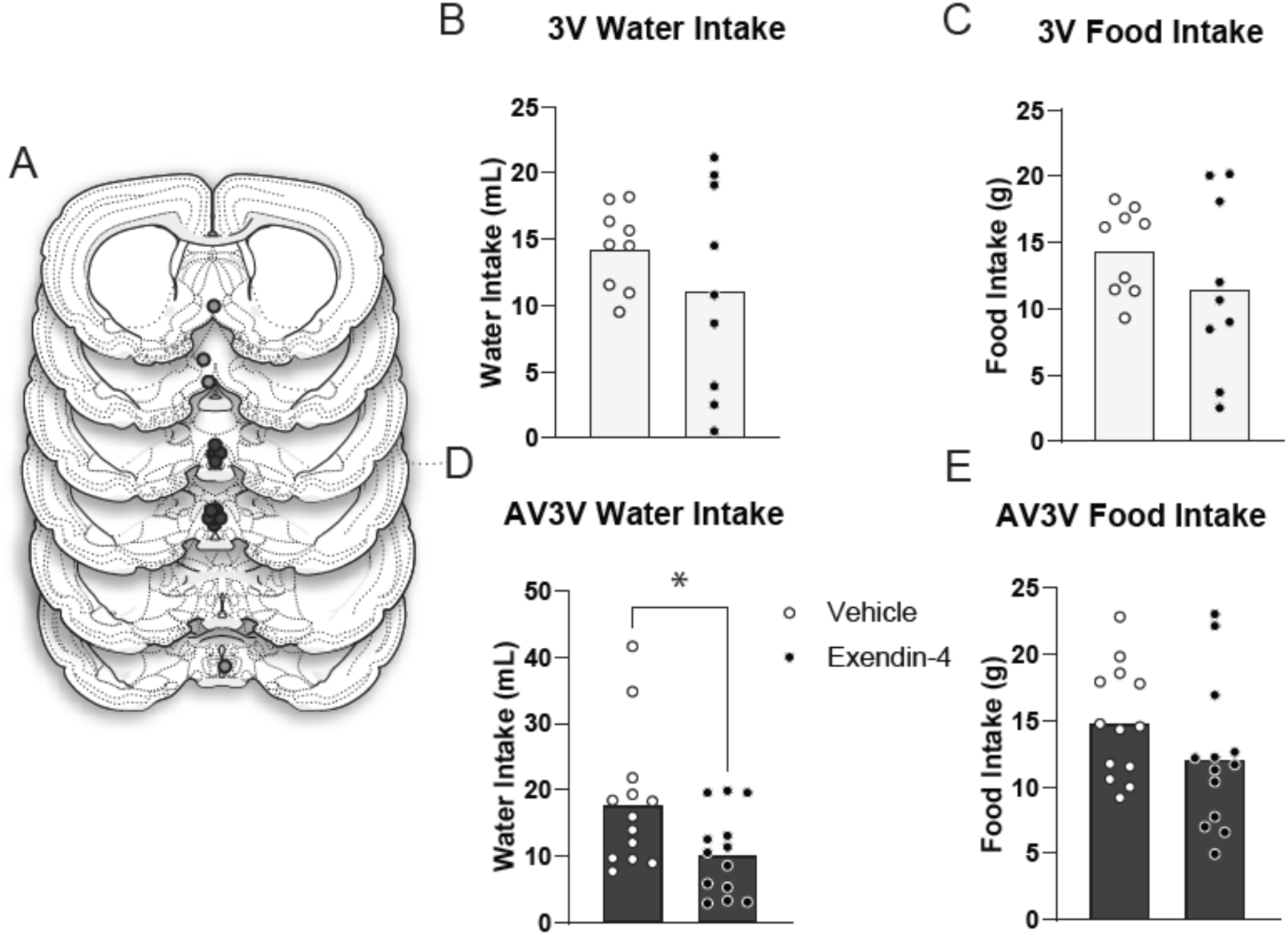
AV3V administration of exendin-4 selectively reduces water intake in wildtype rats. Effects of site-specific exendin-4 (Ex4) administration on water and food intake in Long Evans wildtype rats. Rats received vehicle or Ex4 (2.5 ng/1 µl) into the anteroventral third ventricle region (AV3V) or third ventricle (3V) in a counterbalanced repeated-measures design. (A) Representative histological verification of AV3V cannula placements, including AV3V hits (black) and misses (gray). (B-C) Water and food intakes, respectively, following 3V administration of Ex4; neither measure was significantly altered. (D) AV3V-directed Ex4 significantly reduced water intake. (E) AV3V-directed Ex4 did not significantly alter food intake. Asterisks throughout the figure indicate significant differences within a graph (p ≤ 0.05).

## Discussion

GLP-1 has a well-demonstrated role in the control of drinking.^8,15,17,18,20,28–30^ Evidence supports GLP-1 acting as a satiety signal for thirst, but the GLP-1 system in the brain is widespread and previous attempts to elucidate the relevant subset of the GLP-1 system were not successful.^29^ Rather than testing each GLP-1R-expressing population separately, we leveraged an earlier serendipitous finding that Brattleboro rats are hyperresponsive to GLP-1R agonist treatment.^17,20^

By identifying thirst-related differences in the brains of wildtype and Brattleboro rats, we revealed a target structure, the AV3V, for further evaluation. These experiments extended previous findings ^20^ by demonstrating that the difference between Brattleboro rats and wildtype rats is not only a hyperresponsivity, in which the effect of GLP-1R action causes an exaggerated suppression of thirst, but is also a hypersensitivity, in which the suppression of thirst occurs at lower doses in Brattleboro rats. We built upon this finding to demonstrate a genotype by thirst interaction in both Fos- and GLP-1R-immunoreactivity in the AV3V, revealing this as a prime target for subsequent investigation. Finally, interrogation of the AV3V using a variety of convergent approaches fully supported the overarching hypothesis that a projection from the GLP-1-produccing cells in the NTS to the AV3V is responsible for the control of drinking by GLP-1.

The identification of the AV3V is particularly interesting, and fitting with previous work on thirst, because it is known to integrate signals relevant to body fluid homeostasis and drinking ^31–34^. Structures along the *lamina terminalis*, including the MnPO and the OVLT which are comprised by the AV3V, contribute to the detection and integration of osmotic and hormonal signals associated with fluid balance.^35^ Within this context, the present findings raised the possibility that GLP-1-related signals reaching the AV3V could influence the integration of thirst-promoting and drinking-terminating signals. Previous findings involving GLP-1R-expressing neurons within this region have suggested a role for these cells in fluid intake, although pharmacological and cell-specific manipulations have not always produced identical outcomes.^19^ These inconsistencies, together with potential differences across species and experimental approaches, provided additional justification for directly testing the contribution of the NTS-to-AV3V pathway in rats.

Functional manipulation of this pathway provided evidence that NTS neurons projecting to the AV3V are sufficient to influence drinking behavior. Chemogenetic activation of hindbrain neurons projecting to the AV3V significantly reduced water intake. In contrast, activation of the same pathway did not significantly alter food intake. This difference in behavior is particularly important given the well-established ability of GLP-1R agonists to reduce feeding. If activation of the NTS-to-AV3V pathway simply produced a generalized suppression of motivated or ingestive behavior, there would be comparable reductions in feeding. Instead, the selective reduction in water intake suggests that this projection is involved with circuitry that is controlling fluid consumption independently of feeding.

Analysis of drinking microstructure provided additional insight into how activation of the NTS-to-AV3V pathway reduced total fluid intake and is consistent with previous work examining the effects of GLP-1 on drinking behavior. Prior studies have shown that GLP-1-related suppression of fluid intake is characterized primarily by a reduction in the number of drinking bursts rather than the size of bursts.^15^ Consistent with this pattern, chemogenetic activation of the NTS-to-AV3V pathway significantly decreased burst number but did not alter burst size. The similarity between the microstructural effects produced by GLP-1 in previous studies and those observed following NTS-to-AV3V activation provides additional support for the possibility that this pathway contributes to the antidipsogenic actions of GLP-1. The selective manipulation of cells that were TRAPed during the post-drinking period further tested and found support for this hypothesis.

The convergent evidence provided by the two chemogenetic experiments are informative. Activation of the broader NTS-to-AV3V projection and selective reactivation of the post-drinking population both produced a reduction in water intake, no significant suppression of feeding, and a reduction in drinking burst number without a change in burst size. The replication of this behavioral phenotype using two different targeting strategies suggests that neurons recruited in association with drinking represent a functionally relevant component of the NTS-to-AV3V projection. In other words, the ability of the broader pathway to suppress drinking does not appear to happen solely from artificial activation of an anatomically defined projection. A behaviorally recruited subset of that projection is itself sufficient to reproduce the effect. This finding strengthens the possibility that NTS-to-AV3V signaling normally participates in feedback mechanisms that limit continued fluid consumption following water intake.

Although neither of the chemogenetic approaches were designed to target GLP-1 or GLP-1R cells directly, the double-labeling analysis provided an important link to the GLP-1 system. Indeed, a relatively large subset, 32.5% of GLP-1-positive NTS neurons projected to the AV3V. This provides direct anatomical evidence for a GLP-1-positive NTS-to-AV3V projection and establishes a plausible substrate through which endogenous NTS-derived GLP-1 signals could influence the AV3V. Together with the evidence from other experiments in this report, the site-specific injections of Ex4 provide strong evidence for a role of GLP-1R signaling within the AV3V itself. Direct administration of Ex4 into the AV3V significantly reduced water intake in wildtype rats without significantly affecting food intake. This result is important because it reproduces the same behavioral dissociation observed following activation of the NTS-to-AV3V projection: water intake was reduced while feeding remained unaffected. Together with the anatomical evidence that GLP-1-positive NTS neurons project to the AV3V, these findings support a model in which GLP-1-related input from the NTS can act within AV3V to control drinking.

Feeding and drinking are closely intertwined ingestive behaviors,^36^ yet accumulating evidence from these studies suggests that they can be differentially controlled by distinct neural circuits. Past studies suggest that feeding-related GLP-1 has both central and peripheral effects, whereas drinking-related GLP-1 is exclusively central.^15^ This functional organization may also have broader implications for understanding the diverse behavioral effects of GLP-1R agonists. GLP-1-responsive circuits are distributed across multiple brain regions,^37,38^ and different neuronal populations may mediate separable components of the behavioral response to GLP-1R activation. For example, past work has demonstrated that neural populations contributing to the ingestive and satiation effects of GLP-1R agonists can be anatomically separable from populations contributing to aversive effects such as nausea.^16^ The present findings suggest that a similar circuit-level framework may be useful when considering fluid intake. Rather than assuming that reduced eating and drinking arise from a single generalized suppression of ingestion, specific GLP-1-responsive pathways may make different contributions to feeding, drinking, and other behavioral outcomes of GLP-1R activation.

The widespread clinical use of GLP-1R agonists for the treatment of obesity and related metabolic disorders ^39^ also highlights the potential translational relevance of these findings. GLP-1R agonists suppress food intake in humans ^40^, and the present results raise the possibility that this effect could be mediated, at least in part, by neural subsystems that are separable from those controlling thirst and fluid intake. If such circuit-level specificity can be established in humans, it may ultimately be possible to design or selectively target GLP-1R pathways that preserve the desired suppression of food intake while minimizing effects on thirst and drinking. More broadly, identifying distinct neural substrates for these behavioral effects could provide a framework for refining GLP-1-based therapies according to their effects on individual components of ingestive behavior.

In conclusion, the present studies identify an NTS-to-AV3V pathway as a component of the neural circuitry controlling fluid intake and provide evidence linking this pathway to central GLP-1 signaling. The findings progressed from the observation of selective hypersensitivity to the antidipsogenic effects of Ex4 in Brattleboro rats to the identification of altered NTS and AV3V signaling, functional demonstration that NTS-to-AV3V activation suppresses drinking, isolation of a post-drinking neuronal population capable of reproducing this effect, anatomical identification of GLP-1-positive neurons within the projection, and pharmacological evidence that GLP-1R activation within the AV3V can reduce water intake. Across these experiments, suppression of drinking was repeatedly dissociable from suppression of feeding, and pathway activation reduced drinking primarily by decreasing the number of drinking bursts rather than the amount consumed within individual bursts. Together, these results support a model in which a GLP-1-containing NTS-to-AV3V pathway contributes to signals that limit continued drinking following fluid consumption. Further transmitter- and pathway-specific studies will be necessary to determine whether endogenous GLP-1 transmission through this circuit is required for normal fluid intake control.

## Materials and Methods

### Animals

Rats used in Experiments 1-3 and 7 (total *n* = 136; 81 wildtype, 55 Brattleboro) were generated from a breeding colony maintained at the University at Buffalo that was originally established using rats obtained from the Rat Resource and Research Center (University of Missouri, Columbia, MO). All rats in the current study were produced from pairings of male and female rats that were heterozygous for the Brattleboro mutation. This protocol produced litters of male and female wildtype Long Evans rats (referred to as wildtype rats), and male and female rats that were homozygous for the Brattleboro mutation (referred to as Brattleboro rats). Rats that were heterozygous for the Brattleboro mutation were also produced in these litters, but were not used as subjects in any experiments. Rats were genotyped between postnatal day (PD) 14-16 with day of birth considered PD 0. On PD 21, rats were weaned into same-sex, same-genotype groups of 2–3 rats per cage. In the few instances when there were not enough rats of the same genotype and sex, rats were weaned into groups of 2–3 with same sex heterozygotes. In Experiment 4-6, adult male (n = 29, 225-275g) and female (n = 30, 150-200g) Sprague-Dawley rats purchased from Inotiv (Indianapolis, IN). Rats in Experiments 1 and 4-7 remained group housed in plastic cages (44 cm × 22.5 cm × 20.5 cm) with corn cob bedding (Inotiv, Indianapolis, IN). At least five days before all behavioral testing, rats in all experiments were moved from standard plastic cages to stainless steel wire-mesh cages (Unifab Corporation, Kalamazoo, MI).

Rats in all experiments were housed in a temperature- and humidity-controlled room, maintained on a 12:12 light:dark cycle, and given *ad libitum* access to standard rodent chow (Inotiv, Madison, WI) and tap water except where noted in the experimental designs. All experimental protocols were approved by the Institutional Animal Care and Use Committee of the State University of New York at Buffalo, and the handling and care of animals was in accordance with the National Institutes of Health Guide for the Care and Use of Laboratory Animals.

### Genotyping

Rats used in Experiments 1-3 and 7 were genotyped using PCR.^41^ Ear tissue was collected between PD 14-16, digested, and DNA was extracted using the REDExtract-N-Amp Tissue PCR Kit (SigmaAldrich, St Louis, MO) to test for the presence of a single base pair deletion found in Brattleboro rats. Primer sequences were: GACGAGCTGGGCTGCTTC and CCTCAGTCCCCCACTTAGCC (forward primer, reverse primer, respectively). The PCR product was digested for 24 hours at 37 °C with a Bcg1 restriction endonuclease (New England BioLabs, Ipswich, MA) that cuts the mutant Brattleboro PCR product in half. After gel electrophoresis using a 2% agarose gel, a single ∼95 bp band was used to indicate the presence of the Brattleboro mutation, a single 222 bp band indicated a wildtype genotype, and the presence of both bands indicated a rat as heterozygous.

### Surgeries and Cannula Verifications

Rats in Experiment 1 were implanted with a chonic indwelling cannula (26 gauge; P1 Technologies, Roanoke, VA) aimed at the lateral ventricle (LV). Rats in Experiment 4 and 5 were implanted with a chronic indwelling cannula (26 gauge; P1 Technologies, Roanoke, VA) aimed at the fourth-ventricle (4V). In the same surgery as 4V cannula implantation, rats in Experiment 4 were injected with AAV-hSyn-hM3D(Gq)-mCherry into the AV3V (0.3 μl, #50474-AAVrg, Addgene, Watertown, MA). For the TRAP experiment (Experiment 5), rats were injected with AAV-cFos-ERT2-Cre-ERT2-PEST (Gene Vector and Virus Core, Stanford University) into the NTS and AAV-DIO-hM3Dq-mCherry (Addgene #44361-AAVrg) in the AV3V. Rats in Experiment 7 were implanted with a chronic indwelling cannula (26 gauge; P1 Technologies, Roanoke, VA) aimed at the AV3V or 3V. Rats were anesthetized using isoflurane gas (Piramal Critical Care, Bethlehem, PA) and secured in a stereotaxic apparatus. Rats then received subcutaneous injections of 0.9% saline (5 mL) and carprofen (5 mg/kg; Pivetal Levafen, Liberty, MO). Septocaine (Septodont, Lancaster, PA) was topically applied to the skull before small burr holes were made through the skull. Each cannula was secured to the skull using bone screws and dental cement. Cannula placement was verified at the conclusion of all experiments by an injection of 1 µl of ink postmortem. Gross visualization of ink in the targeted areas was used as an indication of accurate placement. All rats in the experiments that had visible ink in the targeted region were, therefore, included in the analyses. Virus injection location and expression of mCherry were evaluated by immunohistochemistry with antibodies against red fluorescent protein (RFP) as described below.

**Table 1.**
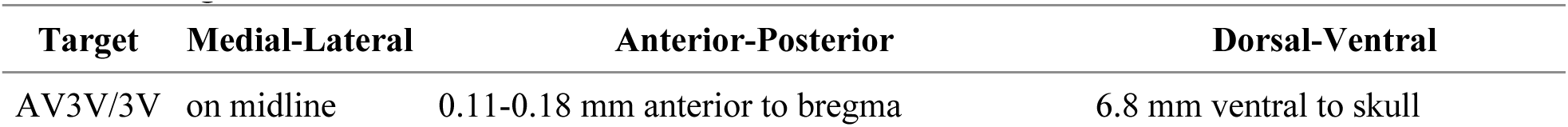
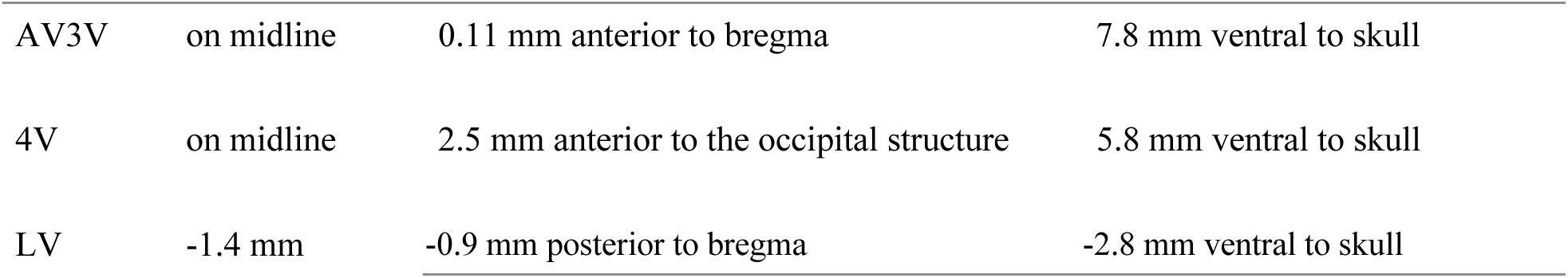
Surgical coordinates.

### Drug Injections and Intake Measures

Injections in all experiments were made with a 33-gauge injection cannula (P1 Technologies, Roanoke, VA). The injection cannula was connected to a 2 µl Hamilton syringe with water-filled PE-50 tubing. Injection cannulae were held in place for approximately 30 s after each injection. Water bottles and food hoppers were weighed before and after the testing periods. Measures of total food and water intakes were obtained using the difference of the pre- and post-test weight measurements. Food crumbs under and in the cages were collected and included in the calculations to determine food intake. Water bottles were placed behind an electrically isolated plate with a 3.175 mm wide opening through which the rat needed to lick to reach the water bottle spout. This minimized non-tongue contact with the spout. All rats were habituated to these cages and bottle arrangement for at least 5 d. Contact lickometers (designed and constructed by the University of Pennsylvania Psychology Electronics Shop) were used to record time-stamped licks. Based on previous analyses, a pause criterion of 1 second was used such that a “burst” was defined as at least two licks with an interlick interval less than a second. A pause of 1 second or longer marked the termination of a given burst.^42–44^ The lickometers connected to a computer using an integrated USB digital I/O device (National Instruments, Austin, TX). Data were collected and processed using custom software in a MATLAB (The MathWorks, Natick, MA) environment.

### Tissue collection and Preparation

Rats in all experiments were anesthetized with ketamine and xylazine (70/5 mg/kg) and transcardially perfused with heparinized saline, followed by phosphate-buffered 4% paraformaldehyde. Brains were removed from the crania and postfixed overnight before being transferred to a phosphate-buffered 20% sucrose solution. Brains were cut into three sets of 40 μm coronal sections on a freezing microtome. One set was processed immunohistochemically. All sections were stored in cryoprotectant until immunohistochemical processing.

In Experiment 2, Fos immunohistochemistry was performed using published protocols.^29,45^ Sections were washed in Tris-buffered saline (TBS) and then incubated in TBS with 0.3% H2O2. Sections were then incubated overnight in rabbit anti-Fos (1:500; Cell Signaling) in TBS containing 0.2% Triton X-100 and 3% normal donkey serum. After further washing, sections were incubated in biotinylated donkey anti-rabbit IgG (1:1000; Jackson ImmunoResearch). The sections were washed and incubated with an avidin-biotin-peroxidase complex (1:333; Elite Kit, Vector Laboratories), washed again with TBS, and followed by washing with 50 mM Tris. Sections were reacted with 3,3’-diaminobenzidine (DAB) and 0.025% H2O2 in 50 mM Tris for 20 minutes. The reaction was stopped using TBS washes. Sections were mounted on slides, and coverslipped for analysis.

In Experiment 3, brain sections were processed for GLP-1R expression. The procedure was identical to that in Experiment 2, except for the antibodies used. The primary antibody was mouse *anti*-GLP-1R (1:2000; DSHB Hybridoma Product Mab 7F38), and the secondary antibody was biotin-SP-conjugated donkey anti-mouse IgG (1:1000; Jackson ImmunoResearch Laboratories, West Grove, PA).

In Experiment 6, free-floating sections were processed for double-label immunohistochemistry to test for the presence of GLP-1 in cells that project to the AV3V. Sections were removed from cryoprotectant and rinsed in tris-buffered saline (TBS; pH 7.3). Sections underwent multiple washes in TBS (6 × 10 min), followed by incubation in 0.5% sodium borohydride (NaBH₄) in TBS for 30 minutes at room temperature to reduce background fluorescence. After additional TBS washes (3 × 10 min), sections were incubated overnight at room temperature on a rocker in rabbit anti-GLP-1 (7-37) antibody (Peninsula Laboratories, T-4363; 1:1,000) and guinea pig anti-RFP antibody (SYSY 390 004 Guinea pig; 1:1000) diluted in TBS containing Triton X-100 and normal donkey serum. The following day, sections were washed in TBS and incubated for 2 hours at room temperature in species-specific secondary antibodies: donkey anti-rabbit Alexa Fluor 488 to visualize GLP-1 immunoreactivity (1:500) and donkey anti-guinea pig Alexa Fluor 594 to visualize virus-expressing, mCherry-labeled neurons (1:500). After final washes, tissue was stored at 4°C and subsequently coverslipped with Fluorogel mounting medium. This approach enabled visualization of GLP-1-positive neurons (green) and virus-expressing, mCherry-labeled neurons (red) within the same tissue sections.

### Experimental Designs

#### Experiment 1

Adult male and female wildtype and Brattleboro rats (n = 37; 19 wildtype, 18 Brattleboro) were used. To test if Brattleboro rats are hypersensitive to different doses of Ex4, rats underwent stereotaxic cannulation surgery, with cannulae aimed at the LV. Ex4 was purchased from Bachem (Torrance, CA). A within-subject, partial Latin square, randomized dose-response design was used. Each rat received vehicle (0.9% saline) and five doses of Ex4 (1, 2.5, 5, 15, and 25 ng) into the LV across separate testing sessions. The order of treatments was randomized such that all doses, including vehicle, were administered on each test day, but each animal received only one injection per session and received each treatment condition only once over the course of the study. Thus, every rat was tested under all six treatment conditions, with treatment order counterbalanced by randomization. Treatments were separated by 3 days. Food intake, water intake, and drinking microstructure were measured over the subsequent 24 h.

#### Experiment 2

To determine whether dehydration versus rehydration differentially affects neuronal activation in Brattleboro and wildtype rats (n = 43; 21 wildtype and 22 Brattleboro), rats were water deprived for 24 hours (wildtype rats) or 6 hours (Brattleboro rats) before perfusion as previously shown that 6 hours of deprivation in Brattleboro rats equates to 24 hours in wildtype rats.^17^ Approximately half of the animals in each genotype group were given access to water for 1 hour before perfusion. Water bottles were weighed immediately before and after the testing periods. Total water intake was calculated by taking the difference of the pre- and post-test weight measurements. Animals were perfused 25.5 hours (wildtype) or 7.5 hours (Brattleboro) after the start of water deprivation, and brains were collected for Fos immunohistochemistry.

#### Experiment 3

To determine whether dehydration versus rehydration differentially affects GLP-1R-expressing neuronal activation in Brattleboro and wildtype rats (n = 30; 15 wildtype and 15 Brattleboro), rats were water deprived for 24 hours (wildtype rats) or 6 hours (Brattleboro rats) before perfusion. Approximately half of the animals in each genotype group were given access to water for 1 hour before perfusion. Water bottles were weighed immediately before and after the testing periods. Total water intake was calculated by taking the difference of the pre- and post-test weight measurements. Animals were perfused 25.5 hours (wildtype) or 7.5 hours (Brattleboro) after the start of water deprivation, and brains were collected for GLP-1R immunohistochemistry.

#### Experiment 4

We chemogenetically activated AV3V-projecting hindbrain cells to test for an effect on drinking behavior. Sprague Dawley rats (n = 18) received stereotaxic injections of a retrograde excitatory DREADD virus (AAVrg-hSyn-hM3D(Gq)-mCherry) into the AV3V four weeks prior to behavioral testing to allow for viral expression in projecting hindbrain neurons. In the same surgery, a cannula was implanted into the 4V to allow for intracerebroventricular delivery of CNO or vehicle. Following surgical recovery and viral expression (4 weeks), rats were tested using counterbalanced, within-subjects designs.

To assess the role of the hindbrain to AV3V pathway in drinking behavior, rats were water deprived overnight and then received 4V injections of either CNO (1 μl 18 mM) or vehicle (1μl 32% DMSO in 0.9% saline) using a repeated-measures design with at least three days between test sessions. Twenty minutes after injection, water bottles were returned and water intake was measured over a three-hour period. Food was removed prior to injection and returned after completion of the drinking test to isolate effects on water intake.

To determine whether this same pathway contributes to feeding behavior, the same rats were tested in a separate experiment following 24 h of food deprivation. Rats received 4V injections of CNO or vehicle using a repeated-measures design with at least three days between test sessions. Twenty minutes after injection, food was returned, and rats were allowed to feed freely during the dark phase. Food intake was measured 3 h later.

#### Experiment 5

Adult rats (n = 42) received a 1 μl injection of a Targeted Recombination in Active Populations (TRAP) virus (AAV-cFos-ERT2-Cre-ERT2-PEST, Gene Vector and Virus Core, Stanford University) into the NTS to label neurons that are recruited after drinking. A Cre-dependent retrograde excitatory DREADD virus (AAV-DIO-hM3Dq-mCherry, Addgene #44361-AAVrg) was co-injected into the AV3V. In the same surgery, rats were implanted with a 4V cannula to allow for tamoxifen (4-OHT; Hello Bio Princeton, NJ, USA. Cat #HB6040) and DREADD agonist (C21; Hello Bio. Cat#HB6124) administration. Following viral expression of 4-weeks, animals underwent a standardized dehydration paradigm. Rats were water deprived for 16 hours before the drinking session. Two hours after the return of water, we microinfused 4-OHT to capture neurons activated during the post-ingestive period. Water was then returned three hours after the 4-OHT infusion. This was to target NTS neurons engaged during the post-drinking period using 4-OHT, at a concentration of 50 mM in DMSO. This timing is designed to capture neurons potentially involved in GLP-1 mediated suppression of drinking. After the initial drinking bout to TRAP activated cells, animals were divided into two groups: drinking test group and feeding test group. In the drinking test group, animals received vehicle (1μl of 0.9% saline) or C21 (0.1μg in 1μl 0.9% saline) prior to water access after overnight dehydration. Drinking microstructure was measured using contact lickometers. In the feeding test group, animals were tested for food intake after 24 h food deprivation and following vehicle or C21 administration. Food-deprived rats received vehicle or C21 before food access, and food intake was measured. Brain tissue from drinking and eating test groups that received vehicle was collected to assess a reactivation index. Following behavioral testing, 2-hours after the onset of eating or drinking, brains were collected for anatomical analysis. Free-floating sections were processed for double-label immunohistochemistry to test for the presence of Fos in cells that were TRAPed by drinking.

#### Experiment 6

We performed a double-labeling analysis to determine the cellular identity and projections of neurons projecting to the AV3V from the NTS. Brains were collected from rats (Experiment 4) that received vehicle 90 minutes prior to perfusion in Experiment 4 (n = 10). All animals were dehydrated overnight to ensure recruitment of thirst-related neural circuits. After 60 minutes of water access, rats were anesthetized with isoflurane and transcardially perfused with heparinized saline, followed by phosphate-buffered 4% paraformaldehyde. Brains were removed from the crania and postfixed overnight before being transferred to a phosphate-buffered 30% sucrose solution. Brains were cut into three sets of 40 µm coronal sections on a freezing microtome and tissue sections were stored in cryoprotectant at -20°C. Brains were processed for GLP-1 and RFP immunohistochemistry.

#### Experiment 7

To determine whether Ex4 directly injected within the AV3V region influences feeding or drinking behavior, we used site-specific microinjections and examined food and water intakes in Long Evans rats (n = 26). Rats underwent stereotaxic cannulation surgery, with cannulae aimed either at the AV3V or at the 3V, as an anatomical control. To do this, injector lengths varied. Guide cannulae were positioned dorsal to the 3V, allowing injector extensions of different lengths to selectively target either the AV3V region (1.5 mm projection) or the 3V space (2.0 mm projection). After recovery, animals were tested using a counterbalanced, within-subjects design. Animals with missed cannula placement were excluded from the experiment.

Rats received 1 µl microinjections of vehicle (0.9% saline) or Ex4 (2.5ng) into either the AV3V or the 3V prior to dark phase onset. Food and water intakes were measured over the subsequent 24 h. Treatments were reversed 48 h later, allowing each rat to serve as its own control and receive both treatments.

### Data Analysis

Data are presented as mean ± SEM. Individual data points are included when bars represent one instance in time, but are not included when bars represent averages across time. All statistical analyses were performed using Statistica (StatSoft Inc., Tulsa, OK). Effects were considered statistically significant if *p* ≤ 0.05. ANOVAs were used to examine main effects of sex, genotype, treatment, and interaction effects. T-tests were used for comparisons between two groups. When an ANOVA detected significant interaction effects, the data were further probed using Student-Newman-Keuls post hoc tests. When a main effect of genotype or a significant genotype*drug interaction was detected, genotypes were analyzed separately. All analyses were conducted initially with sex as a variable. When a main effect of sex was not detected, data were collapsed across sex and re-analyzed. Any missing values for immunohistochemistry, drinking pattern, food tests, and water tests results were not replaced.

## Acknowledgements

Parker Alabisi and Gaayathri Varavenkataraman provided valuable technical assistance. Support provided by NIH award DK133818 (DD). Graphical abstracts in Figure 4A (https://BioRender.com/h1bp6s1) and 5A (https://BioRender.com/sijjb77) were created with BioRender.

## Author Contributions

SD, BWS, DB, MJP, and DD conceptualized the study and designed the experiments. SD, DB, MB, JS, and MNP collected the data. SD and JS analyzed the data. SD generated the original manuscript draft. DD edited the manuscript. MB, MNP, JS, DB, BWS, and MJP provided additional review.

## References

1. Gizowski, C., and Bourque, C.W. (2018). The neural basis of homeostatic and anticipatory thirst. Nat Rev Nephrol 14, 11–25. 10.1038/nrneph.2017.149.

2. Rolls, B.J., Wood, R.J., Rolls, E.T., Lind, H., Lind, W., and Ledingham, J.G. (1980). Thirst following water deprivation in humans. Am J Physiol 239, R476–482.

3. Alhadeff, A.L., Mergler, B.D., Zimmer, D.J., Turner, C.A., Reiner, D.J., Schmidt, H.D., Grill, H.J., and Hayes, M.R. (2017). Endogenous Glucagon-like Peptide-1 Receptor Signaling in the Nucleus Tractus Solitarius is Required for Food Intake Control. Neuropsychopharmacology 42, 1471–1479. 10.1038/npp.2016.246.

4. Daniels, D., and Mietlicki-Baase, E.G. (2019). Glucagon-Like Peptide 1 in the Brain: Where Is It Coming From, Where Is It Going? Diabetes 68, 15–17. 10.2337/dbi18-0045.

5. Gutzwiller, J.P., Hruz, P., Huber, A.R., Hamel, C., Zehnder, C., Drewe, J., Gutmann, H., Stanga, Z., Vogel, D., and Beglinger, C. (2006). Glucagon-like peptide-1 is involved in sodium and water homeostasis in humans. Digestion 73, 142–150. 10.1159/000094334.

6. Hayes, M.R., Kanoski, S.E., Alhadeff, A.L., and Grill, H.J. (2011). Comparative effects of the long-acting GLP-1 receptor ligands, liraglutide and exendin-4, on food intake and body weight suppression in rats. Obesity (Silver Spring) 19, 1342–1349. 10.1038/oby.2011.50.

7. Jessen, L., Aulinger, B.A., Hassel, J.L., Roy, K.J., Smith, E.P., Greer, T.M., Woods, S.C., Seeley, R.J., and D’Alessio, D.A. (2012). Suppression of food intake by glucagon-like peptide-1 receptor agonists: relative potencies and role of dipeptidyl peptidase-4. Endocrinology 153, 5735–5745. 10.1210/en.2012-1358.

8. Tang-Christensen, M., Larsen, P.J., Goke, R., Fink-Jensen, A., Jessop, D.S., Moller, M., and Sheikh, S.P. (1996). Central administration of GLP-1-(7-36) amide inhibits food and water intake in rats. Am J Physiol 271, R848–856.

9. Williams, D.L., Baskin, D.G., and Schwartz, M.W. (2009). Evidence that intestinal glucagon-like peptide-1 plays a physiological role in satiety. Endocrinology 150, 1680–1687. 10.1210/en.2008-1045.

10. Leib, D.E., Zimmerman, C.A., Poormoghaddam, A., Huey, E.L., Ahn, J.S., Lin, Y.C., Tan, C.L., Chen, Y., and Knight, Z.A. (2017). The Forebrain Thirst Circuit Drives Drinking through Negative Reinforcement. Neuron 96, 1272–1281 e1274. 10.1016/j.neuron.2017.11.041.

11. Hayes, M.R., Leichner, T.M., Zhao, S., Lee, G.S., Chowansky, A., Zimmer, D., De Jonghe, B.C., Kanoski, S.E., Grill, H.J., and Bence, K.K. (2011). Intracellular signals mediating the food intake-suppressive effects of hindbrain glucagon-like peptide-1 receptor activation. Cell Metab 13, 320–330. 10.1016/j.cmet.2011.02.001.

12. Navarro, M., Rodriquez de Fonseca, F., Alvarez, E., Chowen, J.A., Zueco, J.A., Gomez, R., Eng, J., and Blazquez, E. (1996). Colocalization of glucagon-like peptide-1 (GLP-1) receptors, glucose transporter GLUT-2, and glucokinase mRNAs in rat hypothalamic cells: evidence for a role of GLP-1 receptor agonists as an inhibitory signal for food and water intake. J Neurochem 67, 1982–1991.

13. Volcko, K.L., Carroll, Q.E., Brakey, D.J., and Daniels, D. (2020). High-fat diet alters fluid intake without reducing sensitivity to glucagon-like peptide-1 receptor agonist effects. Physiol Behav 221, 112910. 10.1016/j.physbeh.2020.112910.

14. Holt, M.K., Richards, J.E., Cook, D.R., Brierley, D.I., Williams, D.L., Reimann, F., Gribble, F.M., and Trapp, S. (2019). Preproglucagon Neurons in the Nucleus of the Solitary Tract Are the Main Source of Brain GLP-1, Mediate Stress-Induced Hypophagia, and Limit Unusually Large Intakes of Food. Diabetes 68, 21–33. 10.2337/db18-0729.

15. McKay, N.J., Galante, D.L., and Daniels, D. (2014). Endogenous glucagon-like Peptide-1 reduces drinking behavior and is differentially engaged by water and food intakes in rats. J Neurosci 34, 16417–16423. 10.1523/JNEUROSCI.3267-14.2014.

16. Huang, K.P., Acosta, A.A., Ghidewon, M.Y., McKnight, A.D., Almeida, M.S., Nyema, N.T., Hanchak, N.D., Patel, N., Gbenou, Y.S.K., Adriaenssens, A.E., et al. (2024). Dissociable hindbrain GLP1R circuits for satiety and aversion. Nature 632, 585–593. 10.1038/s41586-024-07685-6.

17. Brakey, D.J., Schatz, K.C., Paul, M.J., and Daniels, D. (2023). The role of glucagon-like peptide-1 (GLP-1) in fluid and food intakes in vasopressin-deficient Brattleboro rats. Physiol Behav 262, 114093. 10.1016/j.physbeh.2023.114093.

18. McKay, N.J., and Daniels, D. (2013). Glucagon-like Peptide-1 receptor agonist administration suppresses both water and saline intake in rats. J Neuroendocrinol 25, 929–938. 10.1111/jne.12086.

19. Augustine, V., Gokce, S.K., Lee, S., Wang, B., Davidson, T.J., Reimann, F., Gribble, F., Deisseroth, K., Lois, C., and Oka, Y. (2018). Hierarchical neural architecture underlying thirst regulation. Nature 555, 204–209. 10.1038/nature25488.

20. David, S.A., Brakey, D.J., Paul, M.J., and Daniels, D. (2025). The role of vasopressin deficiency in the fluid intake suppression hyper-responsivity to central glucagon-like peptide-1 in the Brattleboro rat. Physiol Behav 298, 114958. 10.1016/j.physbeh.2025.114958.

21. Laycock, J.F. (1976). Review: the Brattleboro rat with hereditary hypothalamic diabetes insipidus as an ideal experimental model. Lab Anim 10, 261–270. 10.1258/002367776781035332.

22. Fuller, L.M., and Fitzsimons, J.T. (1988). Thirst in Brattleboro rats. Am J Physiol 255, R217–225. 10.1152/ajpregu.1988.255.2.R217.

23. Saul, G.B., 2nd, Garrity, E.B., Benirschke, K., and Valtin, H. (1968). Inherited hypothalamic diabetes insipidus in the Brattleboro strain of rats. J Hered 59, 113–117. 10.1093/oxfordjournals.jhered.a107660.

24. Schmale, H., and Richter, D. (1984). Single base deletion in the vasopressin gene is the cause of diabetes insipidus in Brattleboro rats. Nature 308, 705–709.

25. Elfont, R.M., and Sokol, H.W. (1987). Salt and water intake in Brattleboro rats with hypothalamic diabetes insipidus. Physiol Behav 39, 53–61. 10.1016/0031-9384(87)90343-x.

26. Demieri, E., Mullane, E.L., Lamb, K.L., Edwards, A.A., Brooker, S.L., David, S.A., Daniels, D., Torregrossa, A.M., and Santollo, J. (2026). A microstructural analysis of sodium and water intake in male and female rats. Physiol Behav 317, 115507. 10.1016/j.physbeh.2026.115507.

27. Sortman, B.W., Mullane, E.L., Lamb, K.L., Edwards, A.A., Torregrossa, A.M., Daniels, D., and Santollo, J. (2026). Drinking microstructure analysis of direct controls of water intake in male and female rats. Physiol Behav 310, 115314. 10.1016/j.physbeh.2026.115314.

28. McKay, N.J., Kanoski, S.E., Hayes, M.R., and Daniels, D. (2011). Glucagon-like peptide-1 receptor agonists suppress water intake independent of effects on food intake. Am J Physiol Regul Integr Comp Physiol 301, R1755–1764. 10.1152/ajpregu.00472.2011.

29. Volcko, K.L., Brakey, D.J., McNamara, T.E., Meyer, M.J., McKay, N.J., Santollo, J., and Daniels, D. (2022). Control of water intake by a pathway from the nucleus of the solitary tract to the paraventricular hypothalamic nucleus. Appetite 172, 105943. 10.1016/j.appet.2022.105943.

30. Wang, T., Edwards, G.L., and Baile, C.A. (1998). Glucagon-like peptide-1 (7-36) amide administered into the third cerebroventricle inhibits water intake in rats. Proc Soc Exp Biol Med 219, 85–91.

31. Johnson, A.K. (1985). The periventricular anteroventral third ventricle (AV3V): its relationship with the subfornical organ and neural systems involved in maintaining body fluid homeostasis. Brain Res Bull 15, 595–601. 10.1016/0361-9230(85)90209-6.

32. Buggy, J., and Fisher, A.E. (1976). Anteroventral third ventricle site of action for angiotensin induced thirst. Pharmacol Biochem Behav 4, 651–660. 10.1016/0091-3057(76)90216-1.

33. Carithers, J., Bealer, S.L., Brody, M.J., and Johnson, A.K. (1980). Fine structural evidence of degeneration in supraoptic nucleus and subfornical organ of rats with lesions in the anteroventral third ventricle. Brain Res 201, 1–12. 10.1016/0006-8993(80)90770-2.

34. Gordon, F.J., Haywood, J.R., Brody, M.J., and Johnson, A.K. (1982). Effect of lesions of the anteroventral third ventricle (AV3V) on the development of hypertension in spontaneously hypertensive rats. Hypertension 4, 387–393. 10.1161/01.hyp.4.3.387.

35. Vento, P.J., and Daniels, D. (2014). The anteroventral third ventricle region is critical for the behavioral desensitization caused by repeated injections of angiotensin II. Behav Brain Res 258, 27–33. 10.1016/j.bbr.2013.10.013.

36. Kissileff, H.R. (1969). Food-associated drinking in the rat. J Comp Physiol Psychol 67, 284–300. 10.1037/h0026773.

37. Kabahizi, A., Wallace, B., Lieu, L., Chau, D., Dong, Y., Hwang, E.S., and Williams, K.W. (2022). Glucagon-like peptide-1 (GLP-1) signalling in the brain: From neural circuits and metabolism to therapeutics. Br J Pharmacol 179, 600–624. 10.1111/bph.15682.

38. Kanoski, S.E., Hayes, M.R., and Skibicka, K.P. (2016). GLP-1 and weight loss: unraveling the diverse neural circuitry. Am J Physiol Regul Integr Comp Physiol 310, R885–895. 10.1152/ajpregu.00520.2015.

39. Kong, F., Zhao, Y., Zhang, W., Wang, X., Wu, T., Zhou, Z., Xu, Y., Xia, L., and Sun, T. (2026). Comprehensive evaluation of GLP-1 receptor agonists: an umbrella review of clinical outcomes across multiple diseases. Nat Commun 17, 972. 10.1038/s41467-025-67701-9.

40. Collins, L., and Costello, R.A. (2024). Glucagon-Like Peptide-1 Receptor Agonists. In StatPearls.

41. Paul, M.J., Peters, N.V., Holder, M.K., Kim, A.M., Whylings, J., Terranova, J.I., and de Vries, G.J. (2016). Atypical Social Development in Vasopressin-Deficient Brattleboro Rats. eNeuro 3. 10.1523/ENEURO.0150-15.2016.

42. Kaplan, J.M., Baird, J. P., & Grill, H. J. (2001). Dissociation of licking and volume intake controls in rats ingesting glucose and maltodextrin. Behavioral neuroscience, 115(1), 188.

43. Baird, J.P., Grill, H.J., and Kaplan, J.M. (1999). Effect of hepatic glucose infusion on glucose intake and licking microstructure in deprived and nondeprived rats. Am J Physiol 277, R1136–1143. 10.1152/ajpregu.1999.277.4.R1136.

44. Schier, L.A., and Spector, A.C. (2016). Behavioral Evidence for More than One Taste Signaling Pathway for Sugars in Rats. J Neurosci 36, 113–124. 10.1523/JNEUROSCI.3356-15.2016.

45. Daniels, D., Markison, S., Grill, H.J., and Kaplan, J.M. (2004). Central structures necessary and sufficient for ingestive and glycemic responses to Urocortin I administration. J Neurosci 24, 11457–11462. 10.1523/JNEUROSCI.2702-04.2004.

